# A cortical basis for ultrasonic call-and-response in gerbils

**DOI:** 10.64898/2026.12.16.774703

**Authors:** Ralph E. Peterson, Michael Genecin, Estelle in ’t Zandt, Violet J. Ivan, David M. Schneider, Dan H. Sanes

## Abstract

Social communication requires coordination between sensory and motor systems. In humans and other vocal species, this coordination enables turn-taking and other vocalization-evoked behaviors, but the mechanisms that link vocal perception to vocal responses remain uncertain. Here, we demonstrate that Mongolian gerbils produce a coordinated set of social-vocal behaviors in response to playback of specific vocalizations. Animals rapidly and robustly emitted ultrasonic vocal responses while approaching the source of vocalizations. The vocal responses were consistent across many trials and widespread across individuals. Furthermore, they displayed individual- and family-specific spectrotemporal acoustic features, akin to contact calls in other species. Bilateral inactivation of the auditory cortex (AC) with muscimol infusion abolished vocal responses, demonstrating a causal link to sensory processing. Wireless recordings from AC during call-and-response behavior showed that vocalization identity and behavioral responses could each be decoded from neural population activity. Together, our findings identify a novel model for ultrasonic auditory communication, establish that AC is necessary for encoding socially instructive vocalizations, and may contribute to the transformation into coordinated antiphonal responses.

## Introduction

Vocal communication is a coordinated social behavior that requires the accurate representation of vocal cues and precise integration with specific motor areas that produce appropriate behavioral responses (Vanderhoff and Bernal Hoverud, 2022; Banerjee and Vallentin, 2022). For example, motor cortical dynamics are necessary for vocal production during counter-singing in Alston’s singing mouse (Okobi Jr et al., 2019; Banerjee et al., 2024), and an orofacial motor cortex projection to auditory cortex (AC) is preferentially expanded, as compared to the house mouse (Isko et al., 2026). In contrast to these motor mechanisms, little is known about how sensory signals are transformed into representations that determine when to vocally respond. However, since AC activity is actively modulated by top-down signals from motor regions that control vocal production (Eliades and Wang, 2003; Eliades and Wang, 2008; Tsunada et al., 2024), its role in vocal communication is of considerable interest.

Animals do not respond indiscriminately to all vocalizations, suggesting that the auditory system must rapidly recognize incoming vocal signals and relay them to downstream social-motor areas for antiphonal production and timing. For example, naked mole rats produce antiphonal responses to playback of soft chirp calls from their own family, but not other families (Barker et al., 2021). Similarly marmosets only respond to phee calls during antiphonal communication (Grijseels et al., 2023). AC may plausibly be involved in this process, as many different call types can be decoded from its activity (Glass and Wollberg Z, 1983; Wang et al., 1995; Meliza and Margoliash, 2012; Gaucher et al., 2013; Carruthers et al., 2015; Robotka et al., 2023; in ‘t Zandt et al., 2026). For example, the representation of guinea pig vocalizations is transformed between thalamus and AC, with L2/3 neurons displaying enhanced call selectivity (Montes-Lourido et al., 2021). Similarly, the neural selectivity for zebra finch vocalizations gradually increases from midbrain to a higher auditory cortex region called NCM (Schneider and Woolley, 2013). Loss-of-function studies suggest that auditory cortices are causally involved in vocalization recognition (Heffner and Heffner, 1986; Hamilton et al., 2021; Yu et al., 2023), but do not address whether the AC is necessary to produce a social response.

While the above observations suggest that AC could serve as an integrative hub for the perceptual transformations that support antiphonal calling, it does not play an obligatory role during all interactive vocal communication. In humans, speech perception is preserved in the absence of primary AC, or during its direct stimulation (Hamilton et al., 2021). Furthermore, pathways that bypass AC are sufficient to support auditory-guided behavior. A non-canonical reticulo-limbic route via medial septum drives stimulus-evoked behavior independently of AC in mice (Zhang et al. 2018). In bats, a frontal auditory field participates in vocal-motor control via inputs that bypass both midbrain and AC (Kobler et al. 1987, Garcia-Rosales et al. 2022). A causal role for AC during interactive vocal communication has not been tested directly.

Gerbils are a favorable species to study interactive vocal communication. From an ethological perspective, they have an expansive vocal repertoire consisting of at least 12 core vocalizations spanning the sonic and ultrasonic frequency ranges (Ter-Mikaelian et al., 2012; Kobayasi and Riquimaroux, 2012; Peterson et al., 2024a). Gerbils are also highly social, living as multi-generational families with pair-bonding and alloparenting. Moreover, gerbils primarily live underground in burrow systems, and must rely heavily on hearing to coordinate social interactions. There is also a rich literature on the gerbil auditory system due to its human-like hearing range, including central connectivity, processing, and perceptual skills (e.g., cochlear development: Harris & Dallos, 1984; Johnson et al., 2009; audiogram & perception: Ryan, 1979; von Trapp et al., 2017; Ferreiro et al., 2020; Yao et al., 2020; cochlear nucleus: Keine et al., 2017; superior olive: Scott et al., 2010; Myoga et al., 2014; Sanes & Rubel 1988; Franken et al., 2018; inferior colliculus: Kreeger et al., 2021; auditory cortex: Buran et al., 2014b; Pachitariu et al., 2015; Yao & Sanes, 2021; anatomy & atlas: Budinger et al. 2009; Radtke-Schuller et al. 2016). However, a significant limitation has been the absence of a repeatable and structured vocalization-associated behavior that could be used as a testbed, similar to zebra finch song or marmoset antiphonal calling.

Here, we report that Mongolian gerbils produce robust and repeatable vocal and phonotactic responses to playback of natural vocalization stimuli. These social behaviors are tuned to specific ultrasonic vocalizations, and are widely observed across individuals. To assess the role of AC in producing antiphonal responses, we performed reversible inactivation experiments. Furthermore, we used wireless silicon probe single-unit recordings during antiphonal behavior. Our results suggest that AC encodes stimulus identity with sufficient resolution to explain the selectivity of antiphonal responses to specific vocalizations, and may also contain information about the likelihood of subsequent vocal behavior.

## Results

### Gerbils produce structured behaviors in responses to specific vocalizations

We first characterized the proximity of gerbil family members (2 parents, 4 pups) as a function of the vocalization type during continuous recordings over a 16-day period (Peterson et al., 2024a; Mitelut et al., 2025). Figure 1A shows the experimental environment which involved continuous video recordings and multi-animal pose tracking (top), coupled with simultaneous audio recordings (bottom). We chose to analyze vocalizations in 6 categories: upward frequency modulated (UFM), downward frequency modulated (DFM), harmonic stacks (Harm), warbles, combination calls (Combo), and alarm calls (Alarm). Figure 1B illustrates a representative spectrogram of each vocalization category (top), along a plot of the cumulative usage across 16 days of family data from one family (bottom, see Peterson et al. 2024a). UFM calls were the most common and Alarm calls the least common. Figure 1C provides a 20 minute example of the production rate for each vocalization category (top), along with the number of family members found in a huddle (bottom). Figure 1D shows a summary of all data, demonstrating that ultrasonic calls were associated with the greatest dispersal, whereas sonic calls were associated with the greatest huddling. These data suggest that social proximity is strongly associated with ultrasonic vocalization usage.

**Figure 1.**
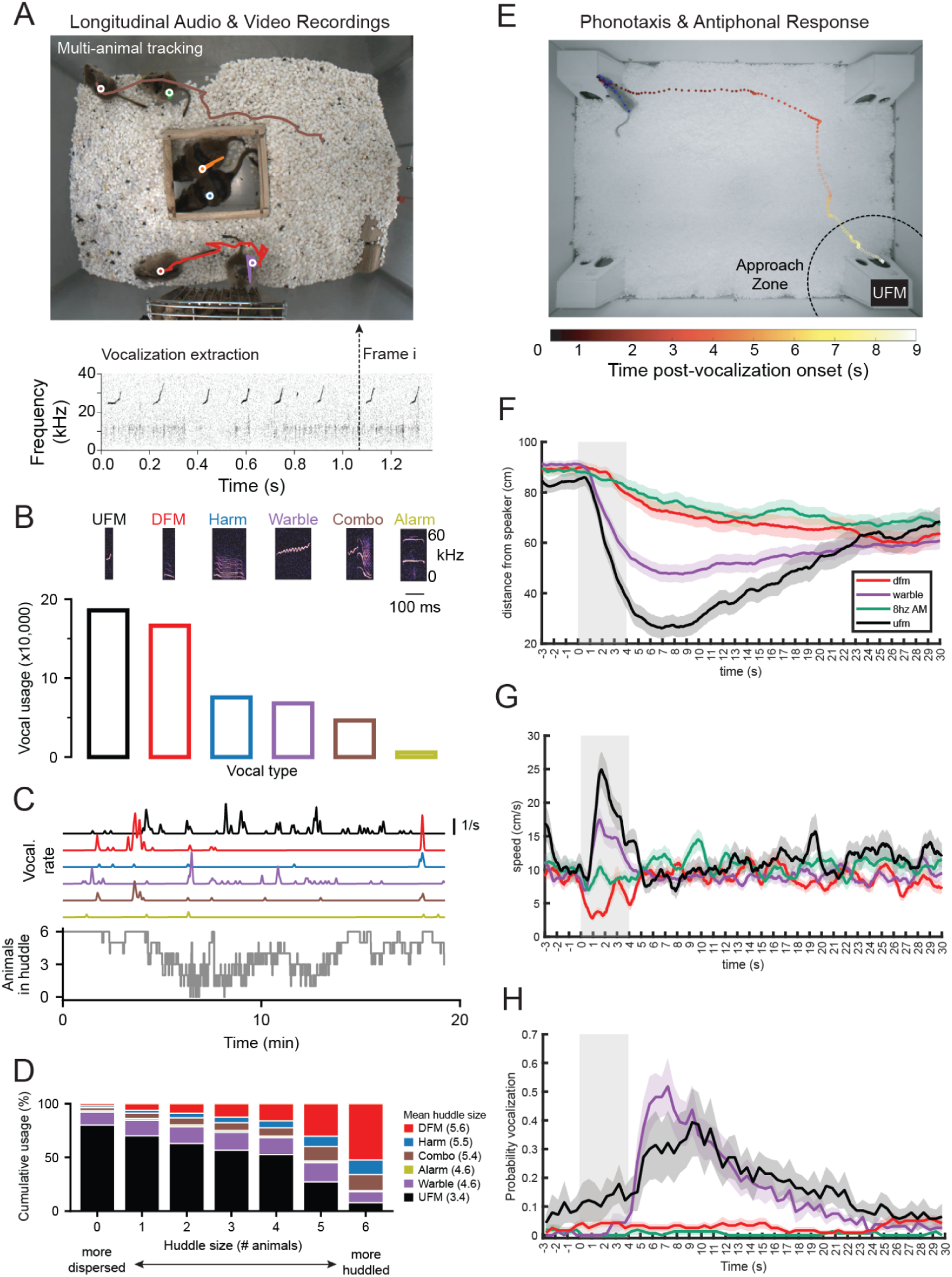
Ultrasonic vocalizations are associated with collective movement and used as a spatial navigational cue. (A) Longitudinal ultrasonic-audio recordings of group behavior. (B) Vocal type usage across all recordings. (C) Vocal type usage (top) varies with animal huddle composition. (D) Vocal type usage during different huddle compositions. (E) Stimuli are pseudorandomly played from 1 of 2 speakers in the arena. (F) Gerbils phonotax towards ultrasonic vocalizations, but not sonic vocalizations or ultrasonic amplitude modulated white noise. (G) Gerbils increase speed quickly after hearing ultrasonic vocalization playback. (H) Gerbils produce vocalizations in response to ultrasonic playback.

During pilot observations of gerbils in a large-scale environment, we noticed that animals tended to approach the side of the cage from which we performed playback of vocalizations. Figure 1E shows the 3 feet x 4 feet experimental environment in which single animals were tested with vocalization playback from one of two different speakers housed at the corners (see Methods). The image shows one gerbil and its travel path towards the playback speaker (UFM) beginning at the onset of vocalization playback. Individual gerbils were challenged with four sounds: UFM call within the 32-47 kHz range (UFM32; see Figure 3), warble, DFM, and amplitude modulated noise (8 Hz). Figure 1F demonstrates that ultrasonic calls (UFM32 and Warble) induce phonotaxis towards the playback speaker, whereas DFMs and 8Hz AM do not. Figure 1G shows that ultrasonic playback induced an increase in animal speed, while DFM calls induced a reduction in animal speed, and control playback caused no change. We also discovered that gerbils emitted antiphonal vocalization bouts that increased dramatically at the offset of playback (Figure 1H). These antiphonal responses were UFM calls within the 24-30 kHz range (See Figure 1A bottom for example).

### Family- and individual-specific antiphonal calls are produced in response to ultrasonic vocalizations

We next established a paradigm for characterizing and quantifying antiphonal responses in isolated gerbils, with the ultimate goal of testing whether AC played a causal role in vocal interactions. A single gerbil was allowed to freely explore a rectangular open field that contained an overhead speaker, and simultaneous video and audio recordings were obtained (Figure 2A). To assess the robustness of the vocal behavior across animals and litters, we used the most potent natural stimulus (UFM32) to induce antiphonal responses in a large number of age-matched animals from four separate families (P40, n=29 gerbils). Twenty trials were pseudorandomly played over a period of 20 minutes. Figure 2B shows a single trial of a robust antiphonal response to the UFM32 stimulus. The antiphonal response itself was also a UFM, but produced at a lower frequency range than the stimulus. Figure 2C summarizes the responses from a single animal across 15 trials, and shows that the antiphonal response peaked after stimulus offset, and persisted for up to 10s. Silent periods before and after the playback period show that animals emit significantly less vocalizations than during the playback period, indicating that the vocal responses are stimulus-evoked (Figure 2A, Supplemental Figure 1). Antiphonal vocalizations were observed in all but two gerbils, but the temporal responses displayed substantial subject-to-subject variation (Figure 2D). Average family responses show that each family has unique response properties (Supplemental Figure 2A). For example, Family 1 and 2 (purple and red) take longer to reach peak vocalization rate than Family 3 and 4. Furthermore, antiphonal responses within a family varied in latency to first vocal response, response magnitude, latency to peak vocal rate, and duration of vocal response (Supplemental Figure 2B). To quantify whether antiphonal calls contained identifying acoustic information, we performed classifier analyses as a function family-of-origin (n=4) or individual animal (n=29), as shown in Figure 2E. The family classier performed at 69-84% correct (Figure 2F; chance level = 25%), and the individual classifier performed at 17-100% for 29 gerbils (Figure 2G; chance level = 3.4%). Therefore, the antiphonal response carries acoustic information that could, in principle, provide identifying information to conspecifics (In ‘t Zandt, et al. 2026).

**Figure 2.**
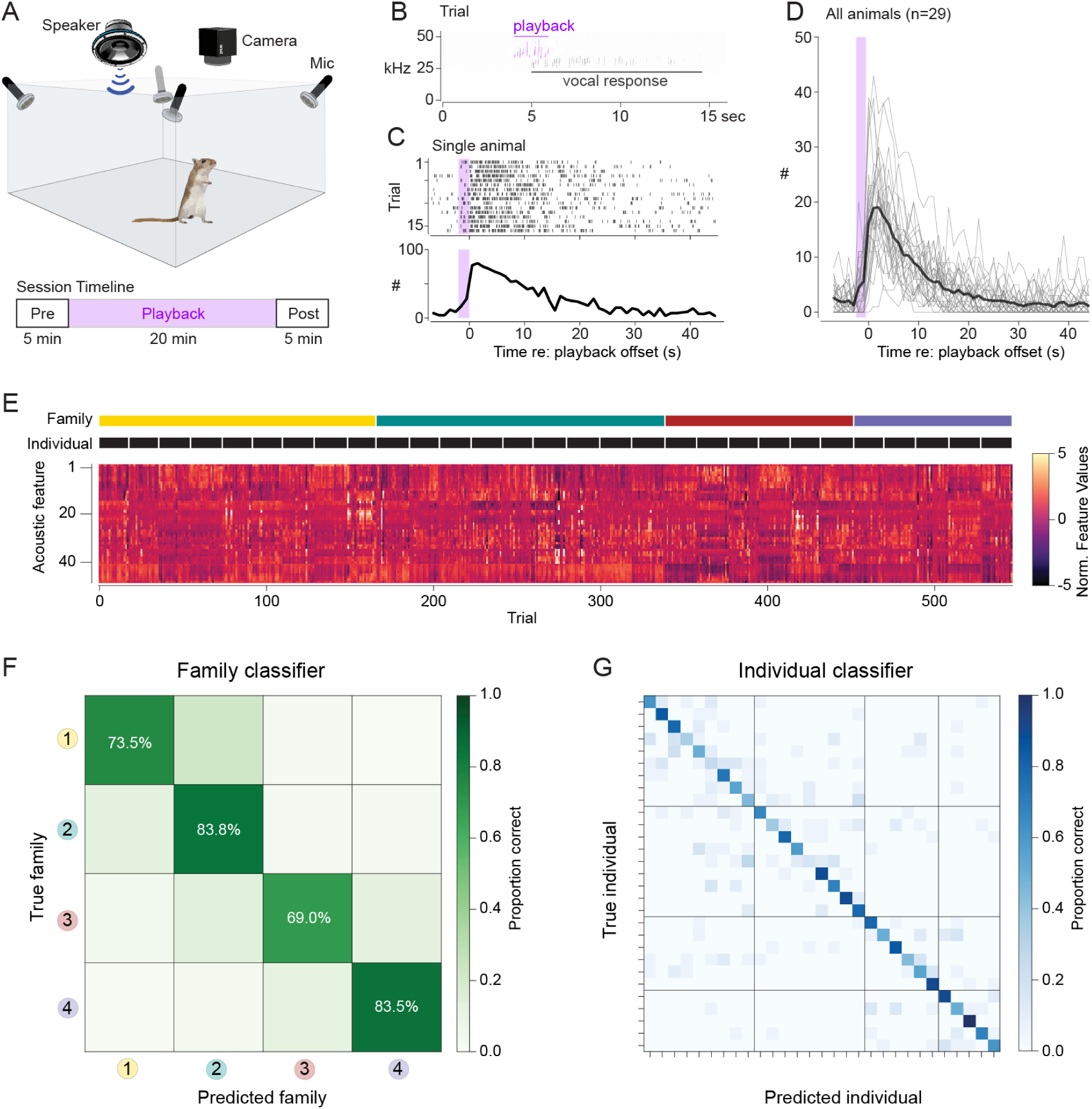
Family- and individual-specific antiphonal calls are produced in response to ultrasonic vocalizations. A.) Playback paradigm. B.) Single trial example of a gerbil producing an ultrasonic antiphonal response to UFM playback. C.) Antiphonal responses are robust across trials. D.) Antiphonal responses are robust across animals, yet exhibit striking variability in response profile. E.) Acoustic feature matrix of antiphonal responses, grouped by animal and family. F–G.) Confusion matrices showing random forest classification of family (F) and individual (G) identity from antiphonal response features.

### Antiphonal responses are elicited preferentially by ultrasonic vocalizations

We next sought to determine whether antiphonal calling was preferentially triggered by specific vocalization categories. Individual gerbils were placed in the testing chamber for 20-30 mins, and challenged with a stimulus set of eleven natural vocalizations and synthetics stimuli (Figure 3A). For this purpose, we selected seven two-second long bouts of natural vocalizations emitted by socially interacting gerbils. The bouts were selected to span a wide spectral range and included some vocalization categories known for their use in specific social contexts (e.g. courtship calls, alarm calls). In addition, we created synthetic stimuli containing spectrotemporal features present in the natural bouts. For example, Pure34 and Pure6 bouts consisted of pure tones with durations and inter-tone-intervals drawn from a distribution of natural vocalization durations and inter-vocalization-intervals. The pure tone frequency used for these stimuli approximates the max power spectral density frequency band observed in UFM and DFM calls, respectively. We also presented a 5 Hz amplitude modulated (AM) white noise spanning the sonic frequency range (0–20 kHz) and an 8 Hz amplitude modulated white noise spanning the UFM frequency range (24–47 kHz). These AM stimuli were intended to resemble the temporal structure of vocal bouts with a frequency range found in sonic or ultrasonic bouts, respectively, but normalized for fundamental frequency by spreading energy out among a wide frequency range.

**Figure 3.**
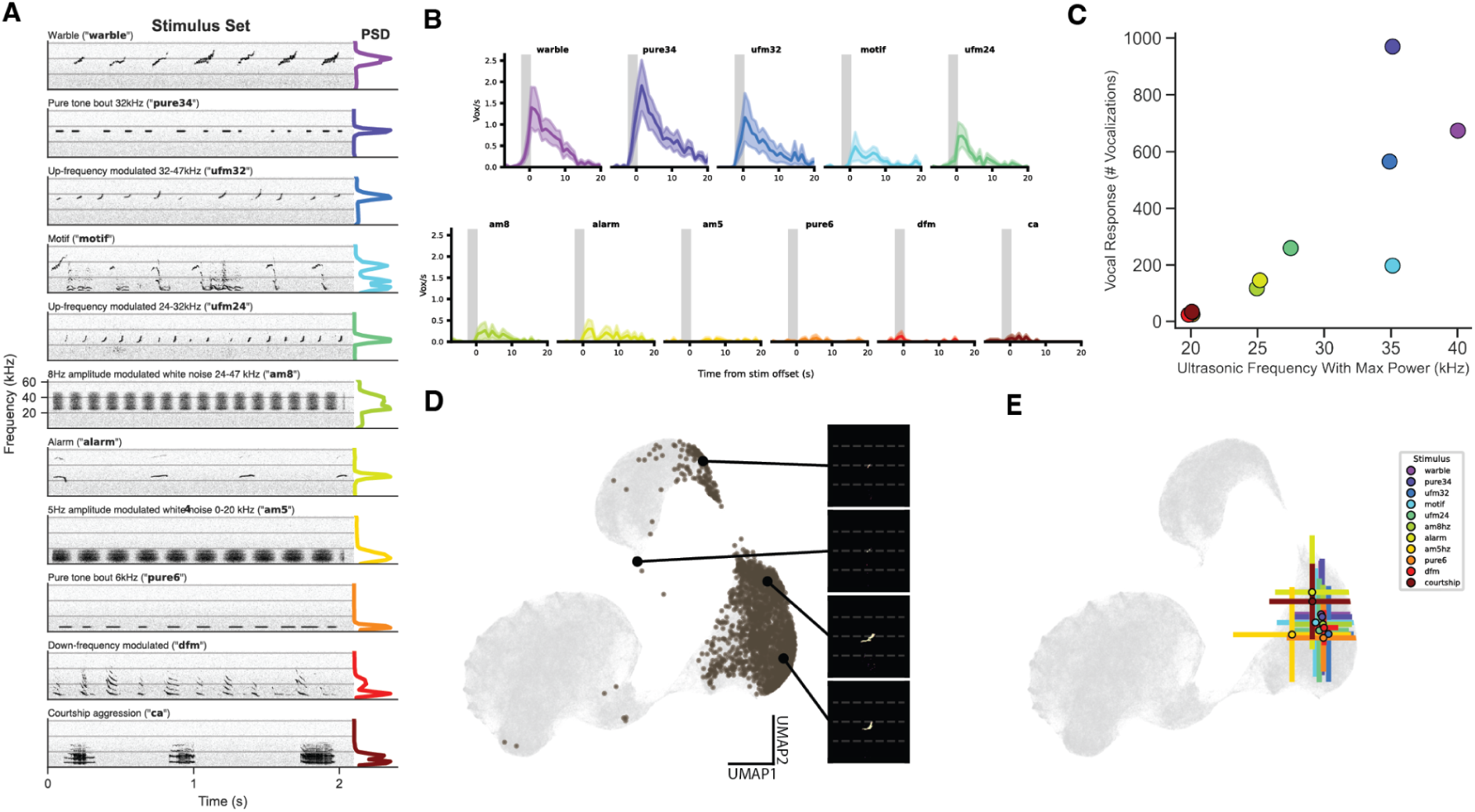
Antiphonal responses are elicited by a subset of vocalization stimuli with specific spectral features. (A) Stimulus set for playback. (B) Antiphonal responses to different stimuli. (C) Antiphonal responses scale as a function of ultrasonic frequency of stimulus. (D) UMAP embedding of the gerbil vocal repertoire. Antiphonal responses are confined to UFM regions of the repertoire. (E) UFMs are used in response to all stimuli.

Gerbils (n=6) produced antiphonal responses to a subset of the stimuli presented, with a strong bias towards stimuli with ultrasonic energy concentrated above 25 kHz (Figure 3B). The magnitude of antiphonal responses scaled with the ultrasonic frequency containing the maximum power (Figure 3C). The antiphonal vocalizations were primarily UFMs with spectra that ranged between 24-32 kHz. Figure 3D plots all recorded antiphonal vocalizations on a UMAP of the gerbil vocal repertoire (Peterson et al., 2024a), and illustrates that the vast majority are located in a focused region. Figure 3E quantifies the spatial distribution of antiphonal responses as a function of the playback stimulus, and shows that they did not differ significantly from one another.

### Auditory cortex is required for antiphonal responses and encodes stimulus identity

Our behavioral findings indicate that antiphonal responses are a coordinated social behavior that require the accurate representation of vocalization acoustic cues. While core auditory cortex (AC) is closely associated with vocalization processing, there are other central auditory regions that could serve as an obligatory relay (e.g., Zhang et al., 2018). To determine whether auditory processing of vocalizations required AC activation, we selectively inactivated this region during the behavioral paradigm. Bilateral cannulae were implanted into AC and, prior to a behavioral session, animals received either an infusion of muscimol or saline, or no infusion (Figure 4A). Infusion sessions were run once per day for a single condition. To assess whether muscimol infusion had a general effect on behavior, we computed the total distance traveled in each of the sessions after muscimol, saline, or no infusion. There was no difference in locomotion behavior between saline and muscimol groups (Figure 4B). However, as shown in Figure 4C, we found that bilateral muscimol infusion largely abolished antiphonal responses (n=3) as illustrated by comparing pre-infusion (first column) to infusion sessions (second column). A second no infusion session (third column) served as a control to ensure that residual effects of muscimol on antiphonal behavior were minimal. In addition, we infused saline (fourth column) to serve as a control for volume injected. Since some AC studies suggest lateralization of auditory processing of vocalizations (Marlin et al., 2015; Levy et al., 2019), we tested whether unilateral inactivations would differentially affect vocal behavior. Either left or right inactivation of AC induced a reduction in vocal behavior, though not total abolition as observed during bilateral inactivation (Supplemental Figure 3). Additional infusion experiments showed reduced antiphonal responses in four animals with variable baseline vocal activity (Supplemental Figure 4). Responses partially returned by 5 h after infusion in one animal, whereas another showed no responses at the 4-h follow-up (Supplemental Figure 4A–B). In two other animals, responses returned in subsequent sessions but remained below their initial control levels (Supplemental Figure 4C–D). One of these animals already showed reduced calling after cannula implantation, with a further reduction following muscimol infusion (Supplemental Figure 4D). Thus, muscimol suppression of antiphonal calling was observed across additional animals, although recovery varied.

**Figure 4.**
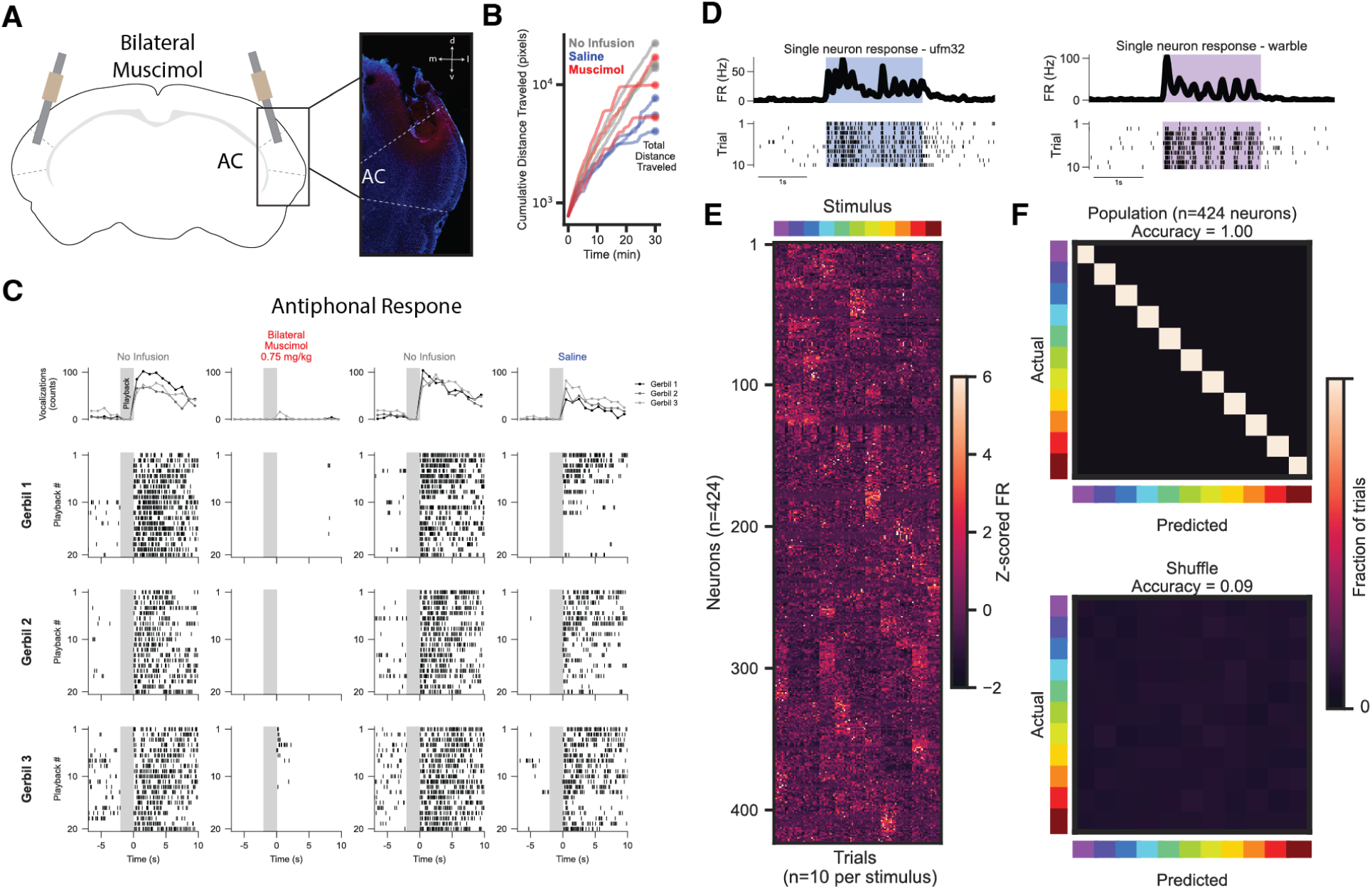
Auditory cortex is required for antiphonal responses and encodes stimulus identity. (A) Schematic of bilateral cannulae implantation sites (left) and confirmation of AC targeting via infusion of Fluoro-Ruby dye (right). (B) Cumulative distance traveled per session, showing that muscimol does not have a general effect on locomotion. (C) Antiphonal responses for 3 gerbils after no infusion, bilateral muscimol infusion (0.75 mg/ml), a second no-infusion session, and saline infusion. Top: vocalization counts per gerbil. Bottom: single-trial rasters. All sessions were performed on separate days; listed in chronological order. (D) Single neuron responses to ufm32 (left) and warble (right) stimuli. Top: summed neural response over trials. Bottom: single-trial raster plots. (E) Stimulus response matrix concatenated across all animals and sessions (n = 424 neurons; 10 trials per stimulus). Rows are sorted by hierarchical clustering. (F) Confusion matrices for a linear SVM trained on the population responses in E (top; accuracy = 1.00) and on shuffled data (bottom; accuracy = 0.09).

Given that AC activity is necessary for antiphonal responses (Figure 4A–C), we sought to determine whether neural activity was used exclusively for stimulus decoding or contained information about the decision to produce an antiphonal response. Therefore, gerbils were implanted with 64-channel silicon probes and wireless recordings (n=6) were obtained during the behavioral paradigm introduced in Figure 3 across multiple recording sessions. Figure 4D shows single neuron responses to UFM32 (left) and warble (right) stimuli. To characterize stimulus-evoked neural responses of single neurons, we computed a mean stimulus response vector to each stimulus, wherein we calculated the average neural response over a 300ms window following stimulus onset. We then concatenated responses from all neurons, stimuli, and trials and created a stimulus response matrix which describes the neural population’s responsiveness to each stimulus. Figure 4E shows combined neural responses from all animals and sessions with the rows of the matrix sorted by hierarchical clustering assignment. Some neurons responded to multiple stimuli, some were specifically tuned to single stimuli, and others responded generally to all stimulus types (Supplemental Figure 5). To determine how well individual stimuli could be decoded from the AC population, a linear support vector machine (SVM) was trained to classify each stimulus type based on the neural response matrix. Stimuli were classified with an accuracy of 1.0, whereas a shuffled control matrix did not classify any stimulus (Figure 4F). Classification depends on the number of neurons used for decoding, as shown by individual animal confusion (Supplemental Figure 6).

Gerbils displayed trial-to-trial variability in their antiphonal responses, leading us to ask whether AC responses could predict an animal’s decision to vocalize on a given trial. Supplemental Figure 7A shows an example single neuron that displayed a higher firing rate on antiphonal response trials (green) than on trials for which no behavioral response occurred (red). To quantify the relationship between neural responsiveness and antiphonal response, we computed R-squared values between stimulus-evoked neural responses during the 300ms window following stimulus onset and antiphonal response strength (sum of all vocalization in 10s after stimulus offset). The analysis window was chosen to avoid any overlap with antiphonal vocalizations which could occur during the playback. Supplemental Figure 7B shows example correlations from 3 neurons that displayed high, medium, and low correlations between stimulus-evoked activity and antiphonal response strength. Supplemental Figure 7C plots a population histogram of these correlations for both ufm32 and warble calls, indicating that a subset of AC neurons contains rich behavior-related information that is predictive of rapid antiphonal responses. To test this idea, we evaluated populations of simultaneously recorded neurons which often displayed a bimodal response pattern according to whether the animal vocally responded on that trial (Supplemental Figure 7D–E). AC population activity can decode vocal response probability significantly above chance levels (Supplemental Figure 7F).

## Discussion

Understanding how the brain converts social signals into appropriate behavioral responses often relies on paradigms in which animals are trained with arbitrary stimuli and rewarded responses. However, trained behaviors and their neural underpinnings have an uncertain relationship to an animal’s natural repertoire. This is particularly challenging for vocal communication because vocalizations have complex acoustic characteristics and are not always associated with a consistent motor response from the receiver. Here, we leverage an animal model that readily and reproducibly displays a coordinated call-and-response behavior, permitting us to assess the role of auditory perception and AC processing in generating an appropriate antiphonal response. Specifically, we found that AC vocalization encoding is sufficient to explain selective responses during interactive communication, and may participate in the motor response.

Contact calls are ubiquitous in nature and often used to maintain group cohesion or coordinate movements (Marler, 2004; Kondo and Watanabe, 2009). For example, mouse pup calls induce maternal approach and retrieval (Marlin et al. 2015), while specific vocalizations in marmosets induce an antiphonal response from conspecifics (Miller and Wang, 2006). Here, we demonstrate that two ultrasonic vocalization categories, UFM32s and Warbles, can robustly induce both positive phonotaxis and antiphonal responses (Figure 1). Antiphonal responses were time-locked to stimulus presentation, increasing primary at stimulus offset (Figure 2B-D). This finding is not due to a generally high level of spontaneous vocalizations, which were negligible, both before and after the stimulus playback session (Supplemental Figure 1). Furthermore, we were able to decode both family-of-origin and individual identity from the antiphonal responses (Figure 2E-G; Supplemental Figure 2). Taken together with our previous report showing that gerbil families have unique vocal dialects (Peterson et al., 2024a), we suggest that the antiphonal responses are contact calls that provide information about the sender’s traits and location. An example of this is found in naked mole rats, which identify individuals and social rank from soft chirp vocalizations (Yosida and Okanoya, 2009; Barker et al., 2021). In principle, acoustic information in vocalizations that convey conspecific traits could be useful in the natural environment where colonies can abut one another (Agren et al., 1989), and within the underground burrow system where as many as 20 extended family members must coordinate their behavior in long dark tunnels (Scheibler et al., 2006). Consistent with this idea, wild house mice preferentially deploy vocalization when entering or leaving a social group, and this is correlated with previous time spent together (Jourjine et al., 2025). Therefore acoustic communication may play a more direct role in identification than previously thought.

To assess the acoustic profile of vocalizations that induce antiphonal behavior, we challenged gerbils with an array of 11 natural and synthetic stimuli (Figure 3A). We found that gerbils produce USVs in response to a subset of vocalization types, especially those with significant energy in the ultrasonic range above 25 kHz (Figure 3B, C). It is plausible that these higher frequency USVs signal a higher arousal or motivational state, and that the observed antiphonal responses are a reflection of the perceived vocal state of the sender. For example, rats produce affiliative 50 kHz vocalizations as both “flat” and “frequency modulated” variants, and it has been shown that the frequency modulated variant occurs more in animals with a higher arousal state (e.g. amphetamine treatment or being tickled by an experimenter) and is higher in frequency (Panksepp and Burgdorf, 2000; Wright et al., 2010; Brudzynski, 2013). Intriguingly, the frequency modulated variant (a.k.a. “trill”) closely resembles the gerbil warbles used in this study, suggesting a homologous origin. In contrast to the naked mole rate soft chirp or the marmoset phee call, gerbils did not match their antiphonal responses to the specific vocalization category that elicited the behavior (Figure 3D, E). Rather, the response vocalization was a USV between about 24-32 kHz. Gerbils in this study performed the behavior in isolation which has been shown to enhance social need, suggesting that animals may have been in a relatively high arousal state. Therefore, a manipulation of social state will be required to determine its effect on stimulus specificity and efficacy.

The AC is a plausible candidate to parse the subtle acoustic features that are present in different vocalizations that do or do not elicit an antiphonal response. In fact, AC encoding of vocalization categories is well-documented (Wang et al., 1995; Meliza and Margoliash, 2012; Schneider and Woolley, 2013; Carruthers et al., 2015; Montes-Lourido et al., 2021; Robotka et al., 2023; in ‘t Zandt et al., 2026), but there are other central auditory pathways that bypass core AC and could serve as an obligatory relay for this behavior (Zhang et al., 2018). Although lesion and inactivation studies in gerbils suggest that AC is necessary for some perceptual tasks (Ohl et al., 1999; Caras and Sanes, 2017), its role in antiphonal behavior remains uncertain because no loss-of-function experiments have been conducted. To address this question, we bilaterally infused AC with muscimol and showed that antiphonal responses were selectively diminished, in comparison to control saline infusions or no infusions (Figure 4A–C). The effect of muscimol inactivation was unlikely to be due to off-target effects (e.g. general motor inactivation), as gerbils continued to produce spontaneous vocalizations (Figure 4C, Gerbil 1 and 3; Supplemental Figure 4), and displayed no differences in distance traveled between muscimol versus saline treatment (Figure 4B). Since lateralized AC processing has been shown for some behaviors (Wetzel et al., 1998; Marlin et al., 2015), we asked whether left versus right AC had a differential effect on antiphonal responses. Muscimol infusion to either side substantially decreased antiphonal responses (Supplemental Figure 3A), suggesting that this behavior is not lateralized. Taken together, these inactivation results indicate that AC activity is necessary for antiphonal behavior, but does not distinguish between a purely sensory role, or more direct involvement in the decision to vocalize.

To provide insight into the role played by AC during antiphonal behavior, we recorded wirelessly from the AC of freely moving gerbils as they engaged in antiphonal behavior (Figure 4D–F). These recordings were obtained from the same animals used to assess the acoustic profile of vocalizations that induce antiphonal behavior (Figure 3). As expected, we observed strong AC single unit responses to all vocalization categories, and very robust decoding of stimulus identity from the activity of neural populations across animals (Figure 4F). Most neurons exhibited high specificity for just 1–3 stimuli (Supplemental Figure 5), which is consistent with prior work in AC processing of vocalizations (Montes-Lourido et al., 2021). Decoding performance was related to the number of neurons recorded (Supplemental Figure 6). Taken together, AC reliably encodes vocalizations thus confirming that it could plausibly parse the acoustic attributes that preferentially induce antiphonal responses.

Finally, we explored whether variability in AC responses during playback could explain variability in antiphonal calling behavior. Since animals displayed trial-to-trial variation in their antiphonal responses, we compared stimulus-evoked activity to antiphonal behavior on a trial-by-trial basis (Supplemental Figure 7A). First, we determined whether single neurons were capable of predicting the behavioral outcome of individual trials for two of the natural vocalizations UFM32s and warbles. We found that 9.4-9.5% of AC neurons displayed R^2^ values of > 0.4 (Supplemental Figure 7B-C). Therefore, AC not only reliably encoded vocalization categories, but could also provide information to downstream regions concerning behavioral choice. Second, we examined whether a low dimensional projection of simultaneously recorded AC units could differentiate antiphonal from non-antiphonal trials (Supplemental Figure 7D–F). We found that the population was in a different state when animals responded, further suggesting that the perception of the stimulus is predictive of the trial outcome. The ability to decode trial outcome from a sensory cortex representation is a compelling phenomenon that has been observed in other sensory modalities, like vision, somatosensation, and olfaction (Poort et al., 2015; Britten et al., 1996; Kwon et al., 2016; Wilson et al., 2017). These observations suggest that early AC activity may contain information about subsequent vocal responding. Whether this relationship reflects local sensory processing, behavioral state, or feedback from other regions remains unclear.

This study introduces ultrasonic antiphonal calling in gerbils as a tractable behavior to investigate the sensorimotor processing of vocal communication. These findings also provide a foundation for experimental approaches to two-way communication with animals (Yovel and Rechavi, 2023). Playback of selected vocalizations reliably elicited both approach and antiphonal calling, providing complementary behavioral measures of the receiver’s response (Figures 1–3). We show that the vocal behavior is robust and individualized in ways that are evolutionarily favorable and exploitable by the auditory system. We found that AC is necessary for antiphonal calling, which need not have been true, considering the vast amount of auditory processing that occurs subcortically or by other cortical regions that receive parallel ascending auditory input (Zhang et al., 2018, Kobler et al. 1987, Garcia-Rosales et al. 2022). Given the involvement of cortex, antiphonal calling is likely more cognitive than reflexive, requiring coordination between numerous cortical areas to achieve proper timing, individual recognition, motor production, and the integration thereof. Finally, we showed that AC can reliably decode stimulus identity and may contribute to the trial variance of the antiphonal responses.

## Materials and Methods

### Experimental animals

Male and female Mongolian gerbils (Meriones unguiculatus) were used for all experiments. All procedures were approved by the University Animal Welfare Committee at New York University and followed the relevant guidelines and regulations. The single-stimulus playback cohort contained 29 animals from four families, with 9, 9, 6, and 5 animals per family (Figure 2). These animals were P40–P44. The multi-stimulus behavioral analysis included six animals (Figure 3). Three animals contributed to the main infusion experiments (Figure 4A-C), and four additional animals contributed to the experiments in Supplemental Figure 4. Neural analyses included 22 sessions across six animals, the same as in Figure 3 (Figure 4D-F).

### Longitudinal recordings and vocalization usage

We analyzed previously acquired synchronized audio/video recordings of a gerbil family containing two adults and four pups (Peterson et al., 2024a, Mitelut et al. 2025). In brief, four ultrasonic microphones (Avisoft CM16/CMPA48AAF-5V) recorded audio at 125 kHz and video (FLIR USB Blackfly S) was acquired at 25 frames/s. Individual animals and huddles were tracked with SLEAP using models trained separately for each family and lighting condition, as described previously (Mitelut et al., 2025). Vocalization embeddings were generated by a variational autoencoder using Autoencoded Vocal Analysis (https://github.com/pearsonlab/autoencoded-vocal-analysis) and clustered into 70 distinct vocalization types using a Gaussian Mixture Model (see Peterson et al. 2024a). For the purpose of this study, vocalization types were manually clustered into 6 major categories.

### Phonotaxis experiment

Phonotaxis experiments were conducted in a 3’ by 4’ arena with Alpha-Dri bedding covering the floor. Four wooden huts were placed in each corner of the arena, with plastic grating covering their entrances. Ribbon tweeters (Fountek) were placed inside two of the huts on opposite corners for auditory stimuli playback. The audio signal passed through a HiFiBerry DAC2 Pro and a Tucker-Davis Technologies SA-1 amplifier prior to playback from the speaker as described in Peterson et al. 2024b.

All habituation sessions and experiments were conducted in the dark, under infrared lighting. All animals were between p65 and p80 at the time of the experiments and group-housed. Both males and females were used. Animals were habituated to the arena with their cage mates for 1 hour, 24 hours prior to audio playback experiments. During playback experiments, each animal was placed in the arena alone and allowed to habituate for 10 minutes, after which between 12 and 20 auditory stimuli were delivered approximately once per minute. All stimuli were presented in 4 second bouts. Video was recorded at 30 frames per second from an overhead infrared camera (WhiteMatter), and audio was recorded from an array of 10 microphones (Avisoft) placed around all sides of the arena, sampling at 125 kHz. Video and audio acquisition was controlled by a PCIe-6346 NIDAQ card (National Instruments).

SLEAP tracked nine body points. Head position was calculated by averaging the nose, top of the head, neck, and both ears. Speaker regions were drawn around the huts containing the speakers. An approach was scored when the animal came within 150 pixels of the speaker within 10 s of stimulus onset.

Chance approach rates were estimated from stimulus-free periods within the same recording. Sham events were matched to the real trials’ starting distances and left/right speaker frequencies. Candidate times were weighted using a kernel density estimate of real onset distances. Events were selected without replacement, with a minimum separation of 80% of the mean intertrial interval. Selection minimized the difference between real and sham distance distributions and was repeated until a two-sample Kolmogorov–Smirnov test gave p ≥ 0.05.

Distance to the active speaker, speed, and vocal responses were aligned to stimulus onset. Scalar speed was estimated using a central difference over a 1-s window. Vocalizations were detected with a separate DAS model trained on calls from the phonotaxis animals and counted in 0.5-s bins. Calls were not separated by category for this analysis. Traces show means and SEM across trials.

### Stimuli and playback experiment

For the single-stimulus experiment, gerbils individually explored an open field during playback of UFM32. Twenty presentations were delivered at pseudorandom intervals. One animal received 19 presentations. Recordings included a 5-min baseline before playback and at least 5 min after playback. For the multi-stimulus experiment, each of the 11 stimuli was presented 10 times in pseudorandom order during a 2-h session. Behavioral comparisons used the first session from each of six animals.

Natural stimuli were selected from recordings of gerbil social interactions. The multi-stimulus set contained seven natural bouts and four synthetic stimuli. Synthetic stimuli included pure-tone bouts at 6 and 34 kHz and amplitude-modulated noise at 5 and 8 Hz. Tone durations and intervals were drawn from natural vocalization distributions. The 5-Hz noise occupied the sonic frequency range. The 8-Hz noise occupied 24–47 kHz.

### Antiphonal vocalization extraction

Antiphonal vocalizations were detected with Deep Audio Segmenter (DAS, Steinfath et al., 2021). The model was trained on 2,019 manually annotated UFM calls. Training used default parameters except for a chunk duration of 8,192 samples, two temporal convolutional network blocks, and nonseparable blocks. Reported precision, recall, and F1 score were 0.96, 0.87, and 0.91. During prediction, the minimum segment duration was 10 ms and gaps shorter than 20 ms were filled. The stimulus playback period was analyzed manually, because DAS frequently labelled stimulus playback as real antiphonal responses.

### Antiphonal response time courses

Vocalization onsets were aligned to stimulus offset and counted in 1-s bins. Long response windows extended from 5 s before stimulus onset to 45 s after offset. A trial was excluded when the next playback began less than 47 s after its onset. Figure 2C shows individual trial rasters and counts summed across eligible trials. We analyzed the first 10 presentations and vocalization counts were summed across these trials for each animal. Trials without vocalizations were retained.

Supplemental Figure 1 calls were counted in intervals spanning 0–5, 5–10, 10–15, 15–20, 20–26, and 26–31 min. Counts in the 6-min interval were multiplied by 5/6 to express all values per 5 min. Means and SEM were calculated across animals. Pre-playback, playback, and post-playback rates were compared using paired, two-sided Wilcoxon signed-rank tests. The playback period spanned 5–26 min, and its count was multiplied by 5/21. P-values were corrected for three comparisons using the Holm procedure.

For family time courses, eligible trials were pooled within each family and summarized as the mean and SEM across trials. Silent trials contributed zero counts. This analysis retained 412 of 579 presentations. To assess playback-evoked responding within each animal, we compared the rate during the 10 s after offset with the rate during the 5 s before onset. These comparisons used one-sided Wilcoxon signed-rank tests with Holm correction across 29 animals.

### Temporal characteristics of antiphonal responses

Latency to the first response was measured relative to stimulus offset. We identified the first call beginning between stimulus onset and 2 s after offset. Trials without a call in this interval were omitted from the latency average.

Response magnitude was the mean number of calls in the 20 s after offset. Peak latency and response duration were calculated from each animal’s trial-averaged vocalization rate in 0.1-s bins. Rates were smoothed with a Gaussian kernel with a standard deviation of 0.5 s. The peak was identified within 20 s after offset.

Response duration was measured from stimulus offset to the first bin after the peak at which the rate fell halfway from the peak to baseline. Baseline was the mean rate during the 5 s before stimulus onset. The crossing search extended to 45 s after offset. Error bars show bootstrap standard errors from 1,000 resamples of each animal’s trials. Only responding trials were resampled for first-response latency.

### Acoustic features and identity decoding

Identity decoding trials were excluded when the next playback began less than 22 s after onset. This yielded 547 trials from 29 animals. Antiphonal calls were extracted from the averaged microphone recording and calls longer than 15 ms were trimmed by 5 ms at each end to eliminate silent periods that could interfere with acoustic feature calculations. Audio was filtered with a fourth-order Butterworth bandpass from 20 kHz to 0.999 times the Nyquist frequency (62.5 kHz). Call boundaries were refined using a threshold of 0.0025 on the absolute signal after Gaussian smoothing with a standard deviation of 20 samples.

Acoustic features were extracted using VocalPy’s implementation of Sound Analysis Tools (SAT), the MATLAB counterpart to Sound Analysis Pro. Spectral flatness was calculated separately with librosa. Spectral features used 512-sample windows and 256-sample hops. Pitch was estimated with YIN over 20–62.5 kHz using a trough threshold of 5. Each feature was summarized by its median across frames. Start and stop frequencies were the median pitch in the first and last thirds of the call. Amplitude and entropy used the implemented 20–31.25-kHz spectral band. Amplitude was expressed on VocalPy’s relative dB scale. Spectral flatness was calculated from the unfiltered call using 256-sample windows, 128-sample hops, and no centered padding, then averaged across frames.

For each trial, we calculated the mean, median, standard deviation, interquartile range, 10th percentile, and 90th percentile of each of these eight call features. Call count was included as an additional predictor, giving 49 features per trial. Trials without calls were retained with a count of zero and undefined acoustic summaries. Separate random forests predicted family and individual identity. Each forest contained 500 trees and used balanced class weights. Performance was assessed with five-fold stratified cross-validation. Confusion matrices were calculated from held-out predictions and normalized within each true class.

The feature matrix in Figure 2E shows standardized features grouped by family and individual. For this display, imputation and scaling were fitted to the training portion of the first fold and applied to all trials. Features were ordered by Ward hierarchical clustering with optimal leaf ordering. Displayed values were limited to ±5 standard deviations.

### Responses to different stimuli

For each stimulus, vocalization counts were averaged across 10 presentations within each animal. We then calculated the mean and SEM across six animals. Silent trials contributed zero counts. Responses were counted in 1s bins and displayed through 20 s after stimulus offset. Response magnitude was the total number of calls across animals and presentations from stimulus onset through 18 s after offset. Stimulus spectra were estimated from recordings of the playback sounds using Welch’s method with 50-sample segments. The ultrasonic peak was the frequency with the greatest power at or above 20 kHz. The spectral profiles beside the stimulus spectrograms show normalized square roots of the power spectra.

### Mapping responses onto the vocal repertoire

Vocal responses were mapped onto the reference repertoire described previously (Peterson et al., 2024a). The reference dataset contained 583,237 vocalizations from three families. For the playback recordings, we selected calls beginning within 30 s after stimulus offset. Trials were excluded when the next playback began less than 32 s after onset.

Spectrograms were calculated with 512-sample windows and 256-sample overlap and resampled to 128 × 128 pixels over 0.5–62.5 kHz. AVA preprocessing used a reference duration of 0.3 s, time stretching, log-magnitude limits of −8 and −5, and no normalization within individual calls. Calls were encoded using the previously trained variational autoencoder with 32 latent dimensions.

A two-dimensional UMAP was fitted to the reference latent means using 20 neighbors, a minimum distance of 0.1, and Euclidean distance. New calls were transformed into this fitted embedding. Preprocessing retained complete batches of 25 calls per recording, yielding 2,775 embedded calls. Seven calls identified as noise were omitted. Example spectrograms were selected near peaks in a kernel density estimate of the response-call embedding.

### Auditory cortex inactivation

The main infusion experiments used three gerbils aged P52–P76. Animals were screened for robust antiphonal responses before surgery. Double guide cannulae (26-gauge, RWD Life Science) were implanted bilaterally in core AC. Guides were aligned along the anterior–posterior axis to target anterior and primary AC. Cannulae were implanted at 15°. The anterior guide was positioned 4.9 mm lateral, 3.9 mm anterior, and 2.0 mm ventral to lambda. Dummy cannulae and dust caps protected the guides between sessions.

Muscimol (Abcam, ab120094) was prepared in 0.9% saline at 0.75 mg/mL. Aliquots were stored at −20°C and thawed before use. Animals were lightly anesthetized with isoflurane during infusion. Infusion cannulae were connected to 10-µL syringes (1801 Gastight, Hamilton) through mineral-oil-filled PE-50 tubing (A-M Systems). A total of 1 µL was delivered to each treated hemisphere at 0.2 µL/min using a programmable syringe pump (NE-1600, New Era). Infusion cannulae remained in place for 4 min after delivery. Animals recovered for 45 min before behavioral testing. Control sessions used saline or no infusion.

Bilateral sessions were conducted in the order of no infusion, muscimol, no infusion, and saline. The second no-infusion session occurred 1–2 days after muscimol. Left and right infusions were tested on separate days in the same animals. Additional infusion and recovery sessions from four animals are shown individually in Supplemental Figure 4. These included same-day follow-up sessions and comparisons before and after implantation.

Cannula targeting was assessed by infusing 2.5% Fluoro-Ruby at 1 µL per hemisphere, followed by vibratome sectioning and Nissl staining.

### Wireless neural recordings and site verification

Wireless neural recordings were performed with the HS-W system from White Matter LLC. Chronically implanted headstages are transiently connected to a wireless logger, which contains a battery and SD card for storing raw data. The logger is controlled by a wireless transceiver which receives control commands via USB from the data acquisition computer. After initiating a recording, the logger begins storing data and a simultaneous TTL is sent from the transceiver to the NIDAQ to indicate the start of an electrophysiology session. A synchronization pulse is sent from the NIDAQ system back to the transceiver to correct for clock drift on the logger. Neural data is acquired at 12,500 Hz and stored on-logger. Data is later downloaded from the logger via a docking station that is connected by USB to the data acquisition computer. During the download process, files are up-sampled to 25,000 Hz.

Procedures were carried out similarly to previous studies in the lab (Caras and Sanes, 2017; Yao et al., 2020; Anbuhl et al., 2022; Paraouty et al., 2023), though with a different wireless electrophysiology system (White Matter LLC). 4 gerbils (2M, 2F) between the ages of P65–P125 were chronically implanted in core left AC with a 4-shank 64-channel silicon probe (Cambridge Neurotech P1 ASSY-236, with molex connector). Before implantation, a 3D printed box was assembled which contained: the probe mounted to a nanodrive (Cambridge Neurotech), a 64 channel stackable amplifier board connected to the probe via flex cable/molex connector (White Matter LLC), and a wireless controller/logger interface board connected to the amplifier via a stacking connector (White Matter LLC). During surgical implantation, the entire box was held with a stereotax, angled to 25°, then the probe was implanted into AC at the following coordinates relative to lambda and the anterior shank of the probe: 4.6mm ML, 3.9mm AP, 2.0mm DV. The probe was driven deeper into tissue when either no activity was present or a recording was already performed in that area. Probes were always driven so that contacts entered entirely new tissue, therefore sessions from the same animal come from non-overlapping populations of neurons. Animals were pre-screened to ensure they were robust vocalizers before selection for implantation of cannulae for muscimol experiments.

Electrode placement was verified histologically as described previously (in ’t Zandt et al., 2026). Animals were deeply anesthetized with isoflurane and given 0.3 mL Euthasol. Transcardial perfusion used 10 mL saline followed by 20 mL 10% formalin. Brains were fixed for at least 2 days, embedded in agar, and cut into 60-µm sections. Sections were mounted on gelatin-coated slides, dried for 24 h, stained with 0.25% thionin, and coverslipped with Permount. Probe tracks were imaged and localized using the gerbil stereotaxic atlas.

### Spike processing and neural response matrices

Recordings were bandpass filtered between 200 and 4,000 Hz and referenced to a common signal across channels. Spikes were sorted with Kilosort and manually curated in Phy. Units labeled as good were retained. For the single-neuron response traces, spikes were counted in 25-ms bins, converted to firing rates, and smoothed with a Gaussian kernel with a standard deviation of 25 ms. For Figure 4E–F and Supplemental Figures 5–6, each trial was represented by its mean firing rate over a 2.5-s window. Responses were z-scored within each neuron across all 110 trials. Corresponding stimuli and presentation numbers were concatenated across sessions to form pseudopopulations.

### Neural stimulus decoding analysis

Spike counts were binned at 25 ms, converted to firing rates, and smoothed with a Gaussian kernel (σ = 25 ms). For each trial, firing rates were averaged from stimulus onset to 500 ms after stimulus offset. Responses were z-scored within each neuron across all 110 trials (10 presentations of each of the 11 stimuli). Neurons were aggregated across multiple sessions, where applicable. This produced response matrices with 110 trial response vectors and neurons as features. Matrices were assembled separately for each animal (Supplemental Figure 6) and for the pooled population across all animals (Figure 4E–F).

Linear support vector machines (SVC, scikit-learn, C=1) were trained to predict stimulus identity. Performance was evaluated using stratified fivefold cross-validation. Each fold used eight presentations per stimulus for training and two for testing. Features were standardized using the training-set mean and standard deviation. Classification accuracy and confusion matrices were calculated from held-out predictions for each animal (Supplemental Figure 6) and the pooled population (Figure 4F).

Significance was assessed using 1,000 random permutations of stimulus labels, repeating the cross-validation procedure for each permutation. The shuffled confusion matrix in Figure 4F was averaged across 100 label permutations. Confusion matrices were normalized within each presented stimulus. Chance accuracy was 1/11.

### Stimulus responsiveness

For each neuron, we calculated the mean firing rate from stimulus onset to 500 ms after stimulus offset on each trial. We subtracted the neuron’s mean firing rate during the 5-s prestimulus period, pooled across all trials. These differences were divided by the standard deviation of stimulus-window firing rates across all 110 trials. For each stimulus, we averaged the absolute normalized responses across its 10 presentations. A neuron was classified as responsive to that stimulus when this mean exceeded 0.9. The threshold was selected by visual inspection of neuronal response profiles. Both increases and decreases in firing contributed to this measure.

### Neural behavioral decoding analysis

We compared stimulus-evoked activity with subsequent antiphonal calling for UFM32 and Warble stimuli. Firing rates were calculated from the first 300 ms after stimulus onset, to avoid potential overlap with vocal responses produced by gerbils during the stimulus playback period. Antiphonal response strength was the number of vocalization onsets during the 10s after stimulus offset. Trials with at least three vocalizations were classified as responding. Trials with zero to two vocalizations were classified as nonresponding.

For each neuron and stimulus, we calculated the squared Pearson correlation between firing rate and vocalization count across 10 presentations. Neuron–stimulus pairs were excluded when either measure had zero variance, leaving 368 neurons for UFM32 and 372 for warble. Example neurons illustrated a range of correlations. Least-squares lines and R² values were calculated from the original data.

Population decoding used simultaneously recorded neurons from sessions containing at least 14 units. Neurons with zero firing-rate variance were excluded. Rates were z-scored within each neuron across all 110 stimulus presentations in its session before cross-validation. Each stimulus was analyzed separately within each session. We retained stimulus blocks containing three to seven responding trials, ensuring at least three trials in each response class. This yielded 17 blocks from 12 sessions in five animals.

For the example heatmap, trials were grouped by response class and neurons were ordered by hierarchical clustering using Ward linkage, Euclidean distance, and optimal leaf ordering. Population responses were projected onto two principal components and classified using logistic regression with L2 regularization and C=1 (scikit-learn). The example projection and decision boundary were fitted to all 10 trials for visualization. Decoding accuracy was evaluated separately using leave-one-out cross-validation. Principal components and the classifier were fitted to nine training trials in each fold and used to classify the remaining trial. Accuracy was the proportion of correctly classified held-out trials.

For each block, response labels were randomly permuted 1,000 times and the cross-validation procedure was repeated. Permutations preserved the number of trials in each response class. Observed accuracy was compared with each block’s mean shuffled accuracy using a two-sided Wilcoxon signed-rank test across all 17 blocks. Each session–stimulus block contributed one paired observation.

## Acknowledgements

The authors thank Melissa Caras and Matt Macedo-Lima for advice on cannulae implantation. We thank Michael Long, Christine Constantinople, and Sarah M.N. Wooley for feedback on the project. We thank Emily Mackevicius for comments on the manuscript. We thank Dima Batenkov and Rafal Urbaniak for helpful discussions about data analysis and modeling. This work was supported by National Institutes of Health Training Program in Computational Neuroscience T90DA059110 (R.E.P.), National Institute on Deafness and Other Communication Disorders at the National Institute of Health (R01DC020279 to D.H.S), and National Institute on Drug Abuse under the BRAIN Initiative (U01DA063581 to D.H.S. and D.M.S.).

---

**Supplemental Figure 1.**
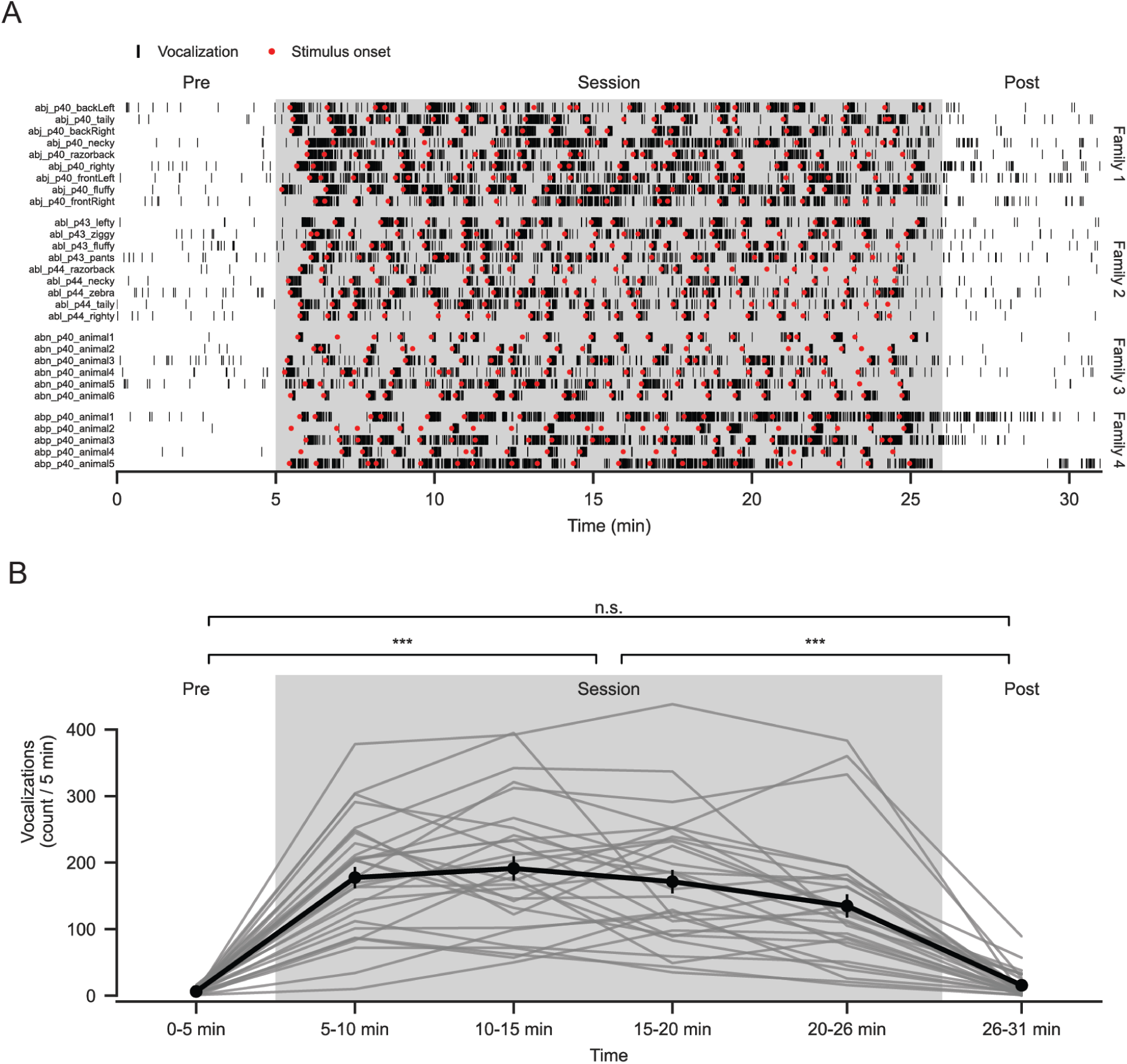
Vocal responses are robust and stimulus-evoked. A.) Vocalization raster for the 29 animals from Figure 2 (4 families, one session each). Each row is one animal, and rows are grouped by family. Black ticks mark vocalization onsets and red dots mark stimulus onsets. The gray shading marks the playback session, during which 20 presentations of a single stimulus were delivered at random intervals (19 for one animal). The session is flanked by a 5-min pre-session baseline with no playback (Pre, 0–5 min) and a 5-min post-session period (Post, 26–31 min). B.) Vocalizations per animal in each time bin, shown as counts per 5 min (the 6-min 20–26 min bin is scaled by 5/6). Gray lines are individual animals. Black shows the mean ± SEM across animals (n = 29). Vocalization rates were higher during the session than before it and fell after it ended (Pre vs. Session and Session vs. Post: both p = 1.1 × 10⁻⁸, two-sided Wilcoxon signed-rank test, Holm-corrected for three comparisons). Post rates did not significantly differ from Pre (p = 0.062, two-sided Wilcoxon signed-rank test, Holm-corrected). ***p < 0.001; n.s., not significant.

**Supplemental Figure 2.**
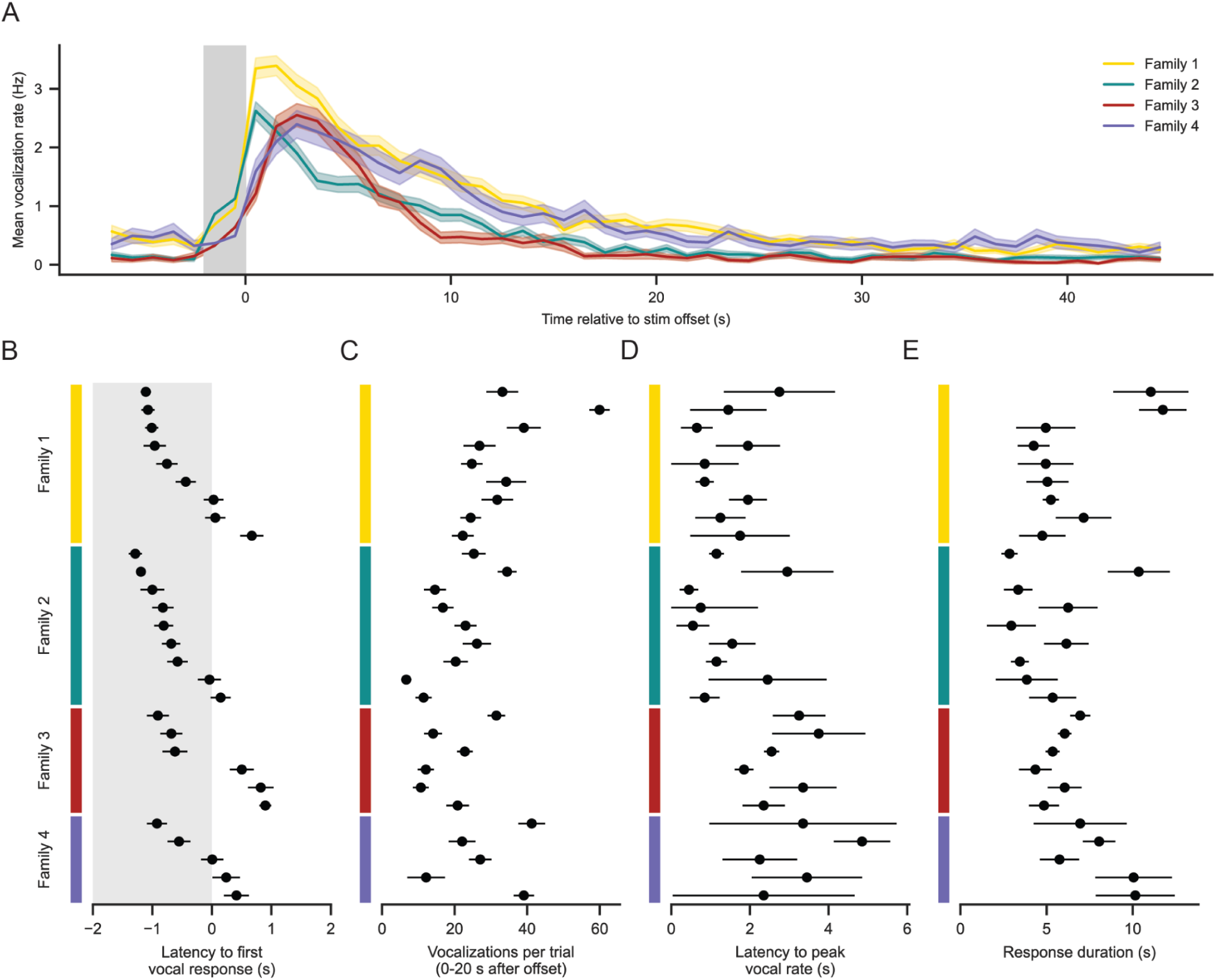
Temporal characteristics of antiphonal responses vary across and within families. A.) Mean vocalization rate across each family. B-E.) Within each family, rows are ordered by latency to first vocal response, and each row is the same animal in all four panels. Dots show each animal’s value and error bars show the bootstrap SE across its trials (1,000 resamples). B.) Latency to first vocal response relative to stimulus offset, averaged across responding trials. Negative latency (gray) are responses during the playback period. C.) Number of vocalizations per trial in the 20 s after offset. D.) Latency to peak of the animal’s trial-averaged vocal rate, relative to stimulus offset (0.1-s bins, Gaussian smoothing σ = 0.5 s). E.) Response duration is calculated as the time after offset at which the trial-averaged rate falls halfway from its peak back to the pre-stimulus baseline.

**Supplemental Figure 3.**
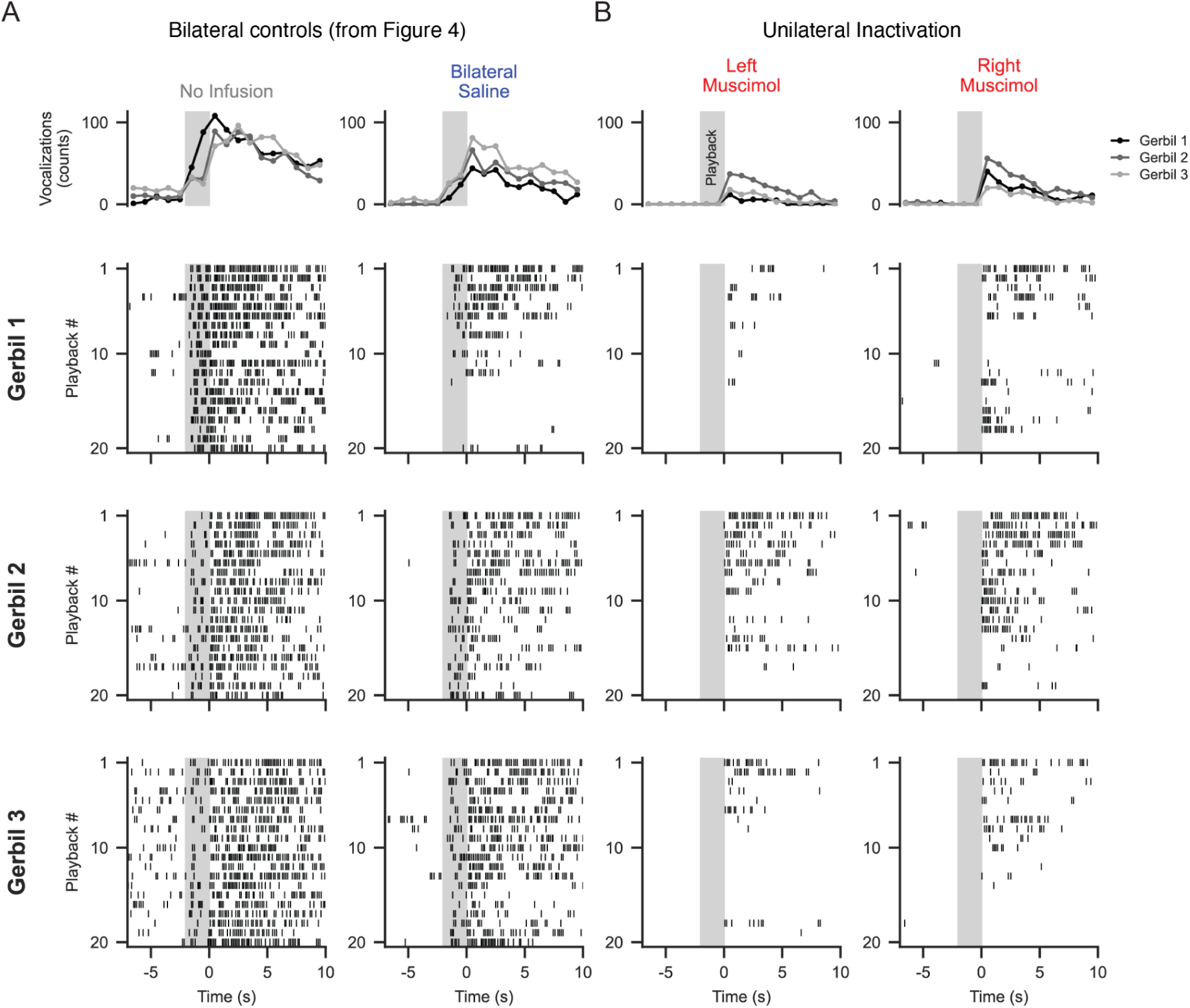
Unilateral auditory cortex inactivation reduces antiphonal responses. (A) No-infusion and bilateral saline controls reproduced from Figure 4C. (B) Vocal responses following muscimol infusion (0.75 mg/ml) into left or right AC. Inactivation of either hemisphere reduced antiphonal calling, though responses remained detectable. Upper plots show vocalization counts across trials for each of three gerbils. Lower plots show the corresponding single-trial rasters, with one row per playback and black ticks marking vocalization onsets. The same animals are shown across conditions. Gray shading marks the 2-s UFM32 playback, with time zero aligned to stimulus offset. Sessions were conducted on separate days.

**Supplemental Figure 4.**
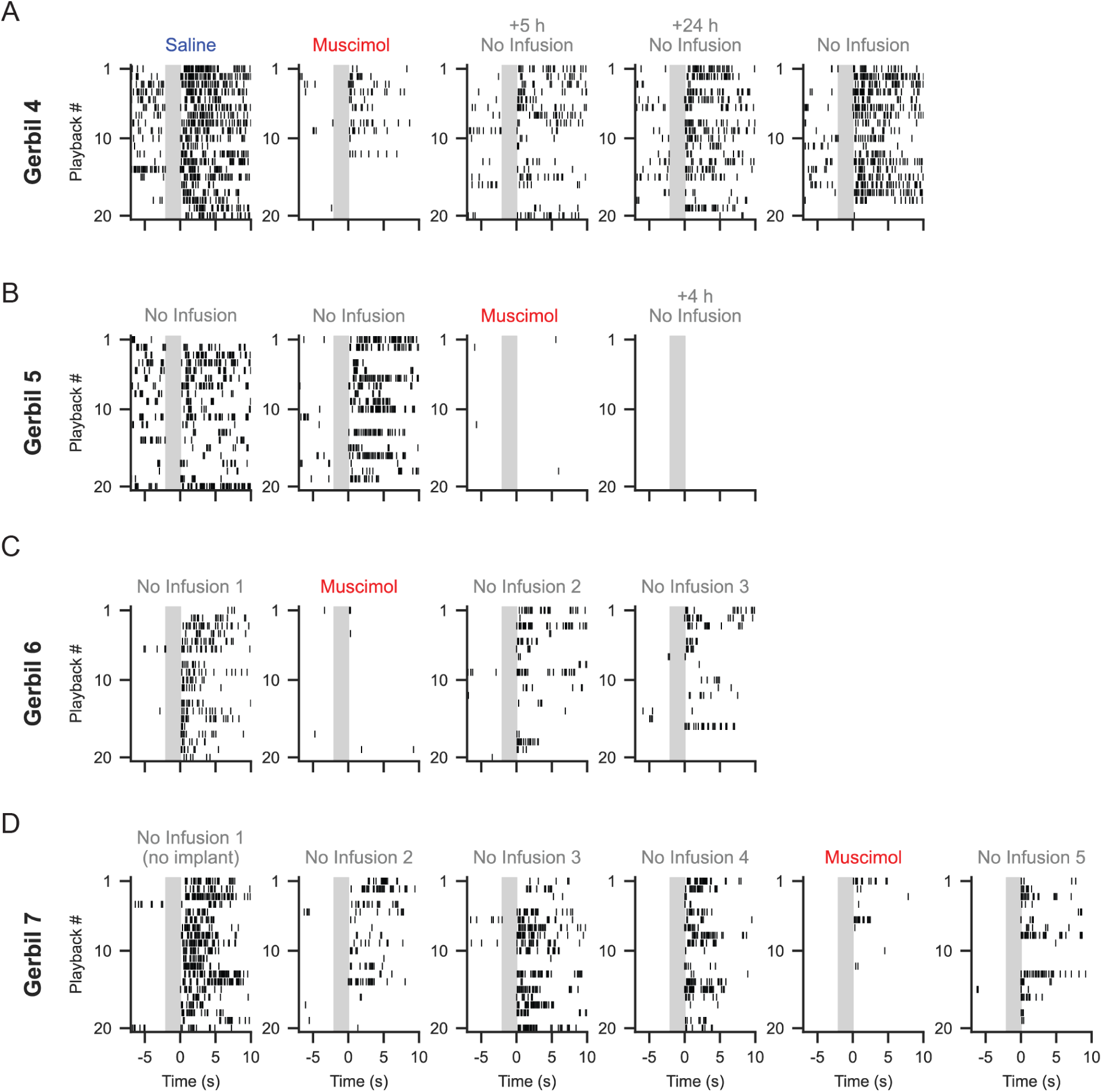
Suppression and recovery of antiphonal responses in additional muscimol infusion experiments. Single-trial vocalization rasters from four additional gerbils. Sessions are arranged chronologically from left to right. Each raster row represents one of 20 UFM32 playbacks. Black ticks indicate vocalization onsets. Gray shading marks the 2-s playback, with time zero aligned to stimulus offset. (A) Vocal responses were reduced after muscimol infusion and partially recovered during follow-up sessions at 5 and 24 h. (B) Two no-infusion sessions preceded muscimol infusion. Responses were nearly abolished after muscimol, and no vocalizations were observed within the displayed windows at the 4-h follow-up. (C) Vocal responses returned in subsequent no-infusion sessions but remained below the initial control level. (D) Vocal responses were lower after cannula implantation than before implantation. Muscimol further reduced responding, followed by partial recovery in the subsequent no-infusion session.

**Supplemental Figure 5.**
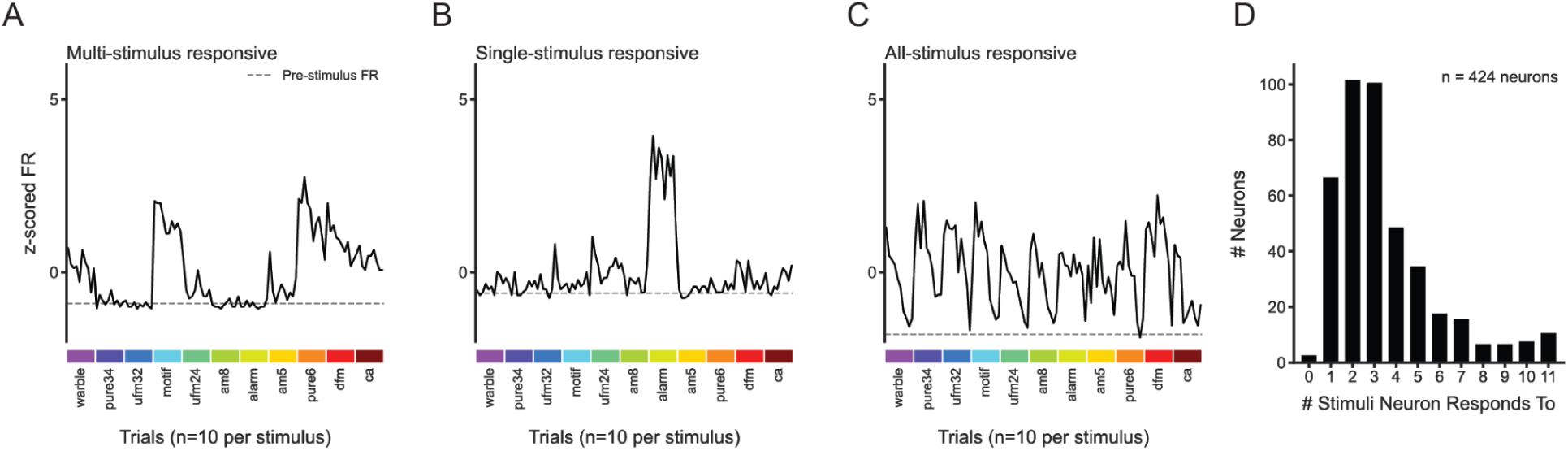
Single neuron response motifs in auditory cortex. (A–C) Example responses of three AC neurons to the 11 stimuli from Figure 3. Each trace shows single-trial firing rates, grouped by stimulus with 10 trials per stimulus. Firing rates were averaged from stimulus onset to 500 ms after offset and z-scored within each neuron across all 110 trials. (D) Distribution of the number of stimuli eliciting a response from each neuron (n = 424, see Methods).

**Supplemental Figure 6.**
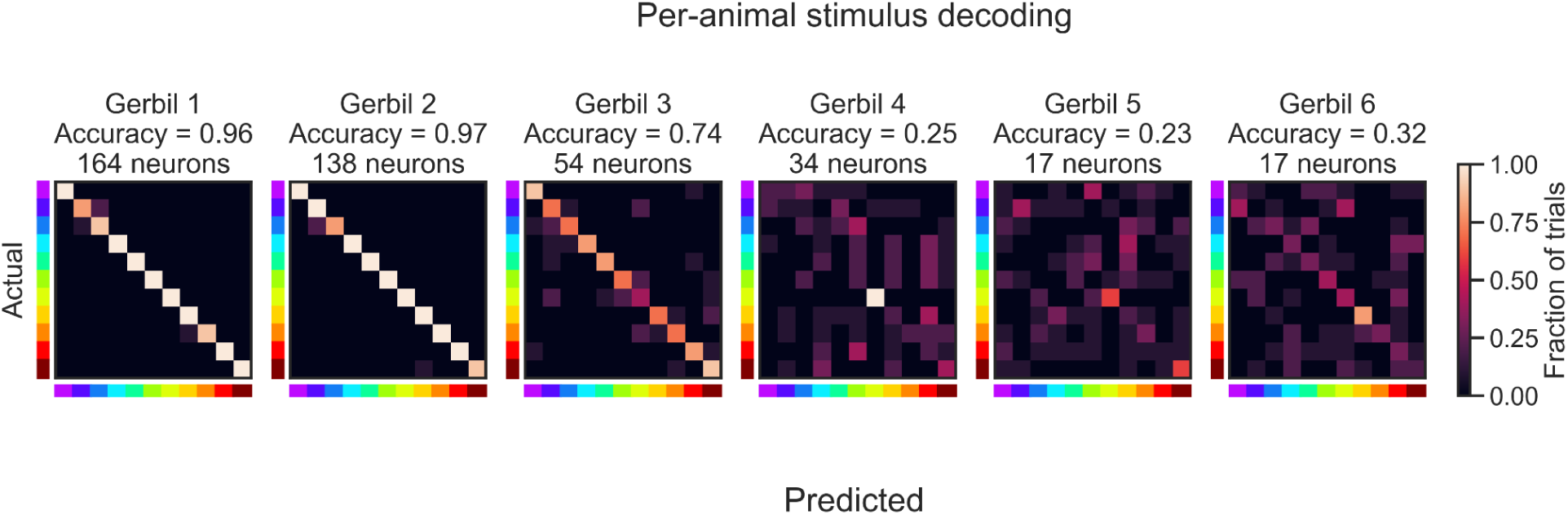
Per-animal decoding of stimulus identity from auditory cortex activity. Confusion matrices for linear SVMs trained separately for six gerbils to distinguish the 11 stimuli. Neurons were pooled across recording sessions within each animal. Firing rates were averaged from stimulus onset to 500 ms after offset. Colored strips identify stimuli using the colors in Figure 3. Classification accuracy and neuron count are shown above each matrix. Chance performance was 9.1% (1/11). Accuracy exceeded shuffled-label controls in all six animals (p = 0.001 for each animal, 1,000 permutations, uncorrected).

**Supplemental Figure 7.**
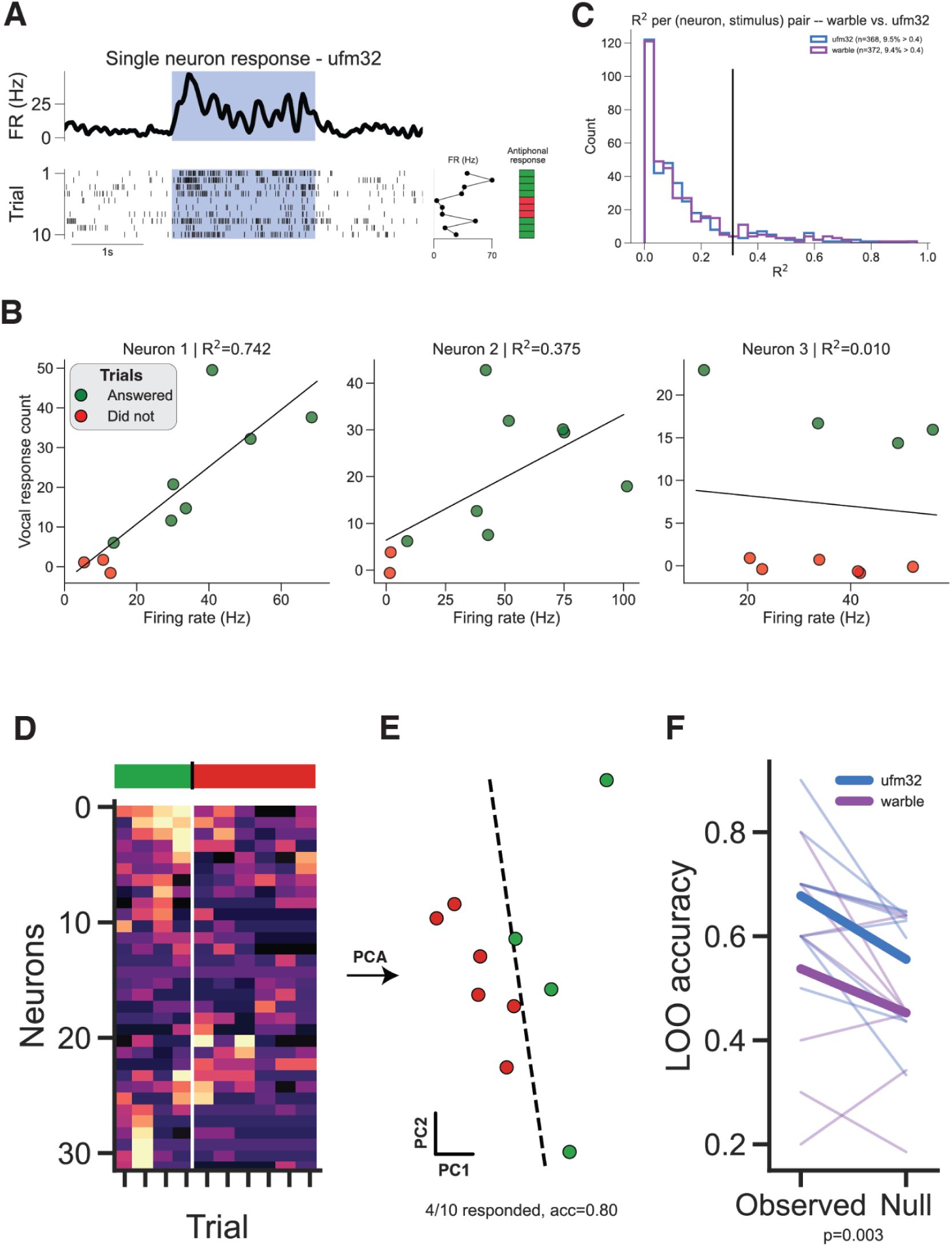
Antiphonal responses can be decoded from auditory cortex activity on a trial-by-trial basis. (A) Single neuron response to the UFM32 stimulus in a session where antiphonal responses were only partially present. Trial-by-trial firing rate (right) is shown alongside a binary indicator of antiphonal response. (B) Correlation between stimulus-evoked firing rate and antiphonal response count across trials for three example neurons with high, medium, and low R². Green: trials with an antiphonal response; red: trials without. (C) Distribution of R² values across all eligible neurons, shown separately for UFM32 and warble, the natural stimuli that maximally induce antiphonal responses. (D–E) A population of simultaneously recorded neurons showing a bimodal response pattern according to whether the animal vocally responded on that trial (D), and the projection of those trials onto the first two principal components (E). (F) Leave-one-out decoding accuracy for trial-level vocal response compared with a null distribution, for UFM32 and Warble.

